# GToTree v2: a user-friendlier workflow for phylogenomics

**DOI:** 10.64898/2026.12.10.772863

**Authors:** Michael D. Lee

## Abstract

**Summary:** The quantity of microbial genomes available for analysis continues to increase rapidly, and placing these genomes into an evolutionary context (i.e., phylogenomics) is a common task for biologists. Introduced in 2019, the original GToTree automated a standard phylogenomics workflow by: accepting wanted reference accessions and local input genomes in various formats; identifying single-copy genes (SCGs); filtering, aligning, trimming, and concatenating SCG alignments, swapping in taxonomy or other useful labels; and ultimately inferring a tree. Here I present GToTree v2, a complete rewrite that retains this core workflow but improves robustness, adds resume capabilities, and incorporates many new features that make GToTree more helpful and even easier to use. For instance, reference genomes the user would like to include can now be directly specified via taxa names, with optional rank-based dereplication settings to keep trees manageable while covering the breadth of diversity desired. Taxon-specifying runs can also auto-select an appropriate SCG-set to use from the 46 newly built SCG-sets spanning various taxonomic groups that come packaged with GToTree. Also included are new helper programs that let the user create their own SCG-sets based on any specified input genomes, relabel the alignments and trees of an already finished run, and help with other tasks. A single command can download taxa-specified reference genomes and create a phylogenomic tree spanning the *Alteromonas* genus auto-dereplicated at the species rank in about 30 seconds on a standard laptop (79 genomes with GTDB release 232). While it takes ~10 minutes to create a phylogenomic tree spanning Bacteria and Archaea auto-dereplicated at the class rank (645 genomes). GToTree continues to give researchers the capability to generate and rapidly iterate phylogenomic trees.

**Availability and implementation:** GToTree is open source under an MIT license and is hosted at github.com/astrobiomike/gtotree. It is implemented as a conda-installable python package and is maintained for MacOS and Linux/Unix-like systems. Detailed documentation and usage examples can be found at astrobiomike.org/gtotree.

## 1. Introduction

Whether newly sequenced genomes come from isolates, metagenome-assembled genomes (MAGs), or single-cell amplified genomes, baseline characterization often includes integrating them with references into a phylogenetic tree for genome-level evolutionary inference (i.e., phylogenomics). Generating a standard concatenated phylogenomic tree involves several steps, e.g.: retrieving reference genomes; parsing input-genome formats and predicting genes when needed; identifying appropriate target genes; filtering potentially problematic genes and genomes; aligning, formatting, trimming, and concatenating gene sets; adding taxonomy or other informative labels; and ultimately making a tree. GToTree was introduced in 2019 to give more researchers the capability to create phylogenomic trees by automating this process (Lee, 2019).

GToTree v2 is a complete rewrite that replaces the initial mixture of BASH and python code into a more standardized and unit-tested python package. On the user side, in addition to improved robustness and feedback/progress reporting, it adds further utility and ease-of-use through taxon/name-based reference selection, optional rank-based dereplication, automatic SCG-set selection, more prepackaged SCG-sets, resume capabilities, and additional helper programs such as one for de novo SCG-set generation. This paper outlines the core workflow of GToTree and highlights some of the many new features added since its initial release (Lee, 2019).

## 2. Description and methods

### 2.1 Primary inputs

There are two primary inputs for a standard GToTree run: 1) the genomes to include in the tree; and 2) which SCG-set to utilize to make the tree.

GToTree accepts input genomes via any combination of five routes: wanted-reference taxon names; nucleotide fasta files; amino-acid fasta files; GenBank files; and NCBI assembly accessions (Kitts, Church, Thibaud-Nissen, et al., 2015). This allows flexibility for the user and ease of specifying, e.g., local-genome fastas along with wanted references based on taxonomy for tree building. A user-provided mapping file can be used to replace specific genome identifiers with more useful information, and/or GTDB (Parks, Chaumeil, Mussig, et al., 2025) or NCBI (Schoch, Ciufo, Domrachev, et al., 2020) taxonomic lineage information can optionally be added to the identifiers, facilitating exploring the resulting tree. The source of every input genome, any relabeling, and its outcome are captured in an output summary table.

If the user specifies reference genomes to be included based on taxonomy, then the target-SCG HMMs to be used can be auto-selected based on what is suitable for the requested references. If there are only local input genomes and/or NCBI accessions, and no references were requested by taxonomy, then specifying the wanted SCG HMMs to use is required. That can be a local file containing HMM profiles (with built-in gathering thresholds) or any of the prepackaged HMM sets (view by running ‘`gtt hmms`’).

### 2.2 Processing

An overview of the main GToTree processing (Fig. 1) is detailed here.

**Fig 1.**
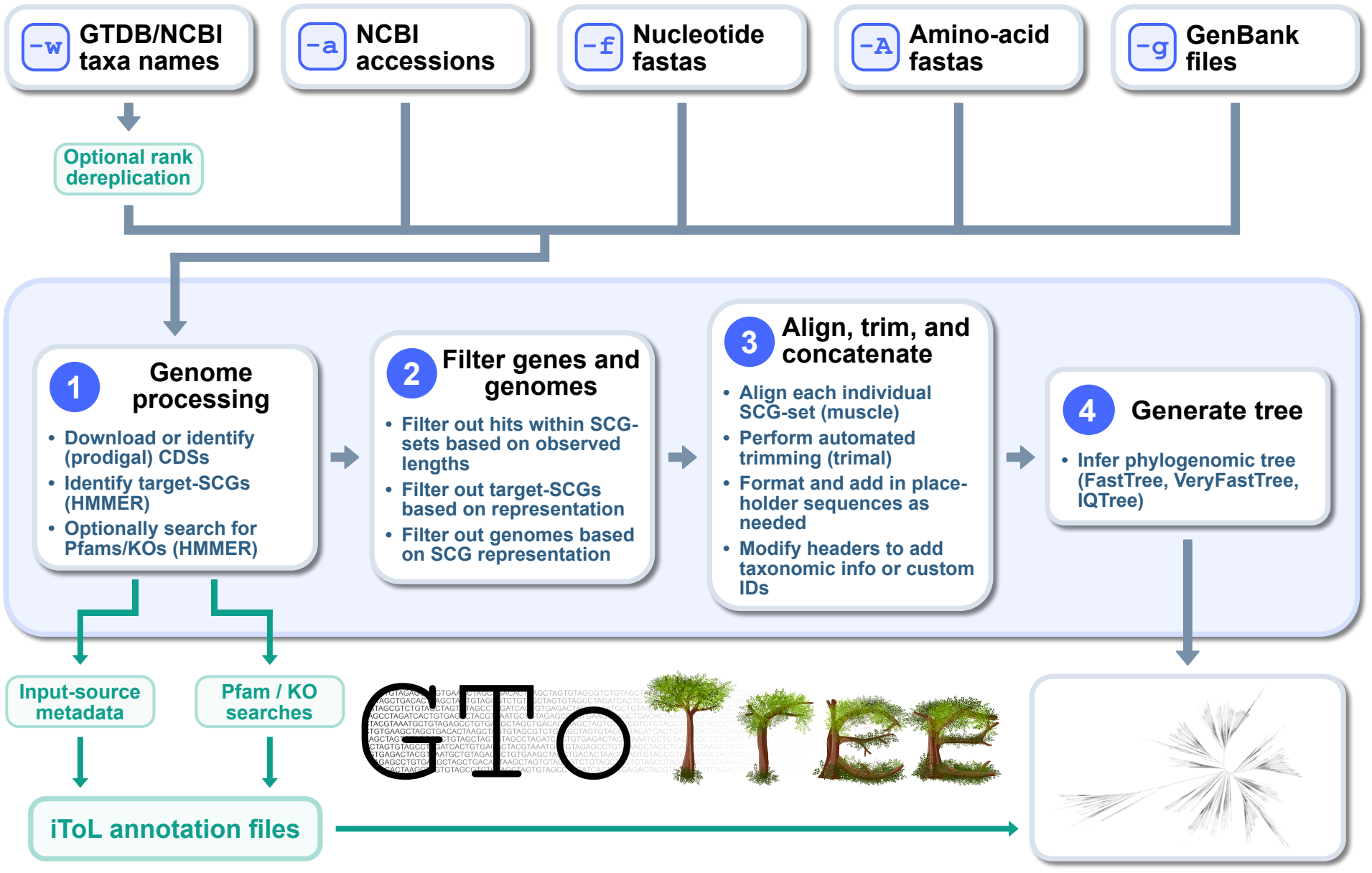
An overview of GToTree’s general workflow

#### 2.2.1 Optionally gather reference genomes based on taxonomy inputs and dereplicate by rank

When reference taxa are requested with ‘`-w | --wanted-ref-tax`’, each is searched in the specified taxonomy source (GTDB by default, or NCBI if set) and then dereplicated at the rank specified with the ‘`--derep-rank`’ parameter. These are described in detail below in section 3.1.

#### 2.2.2 Process individual input genomes and identify target genes

All input routes are converted to a standardized per-genome protein fasta before target-gene searching. For input NCBI accessions, whether provided directly or retrieved via taxonomy specification from GTDB or NCBI, GToTree downloads the protein fasta when available. For other inputs that make a protein fasta available, such as direct amino-acid inputs or GenBank-formatted inputs with annotated amino-acid sequences, those protein sequences are used. If inputs do not have amino-acid sequences available, or when nucleotide mode is requested, genomic nucleotide fastas are passed to prodigal (Hyatt, Chen, LoCascio, et al., 2010) for gene-calling.

The resulting proteins are searched against the selected SCG-set HMM profiles using HMMER (Eddy, 2011) through pyhmmer (Larralde & Zeller, 2023) based on HMM-stored gathering thresholds. By default, a target SCG contributes a sequence from a genome only when exactly one hit is detected in said genome; target genes with multiple hits in that genome are treated as non-single-copy. With ‘`-B | --best-hit-mode’` set, the HMM hit with the lowest E-value is retained, allowing multicopy genes to still contribute one sequence when wanted. If nucleotide mode is enabled, SCGs are still identified from the amino-acid search and the corresponding nucleotide CDS sequences are carried forward for alignment. When KEGG Orthology (KO; Kanehisa, Sato, Kawashima, et al., 2016) and/or Pfam (Mistry, Chuguranksy, Williams, et al., 2021) searching is also requested, those searches are performed during this same per-genome processing stage.

#### 2.2.3 Filter genes and genomes

Gene filtering occurs in two stages. First, within each target SCG, sequences are filtered by length relative to the median length of that SCG across the currently retained genomes. A sequence is retained when its length falls within the user-defined fraction set by ‘`-c | --seq-length-cutoff`’ (default 0.20, corresponding to within ±20% of the median). For example, with the default setting, if all the found genes for a given target SCG had a median length of 100 amino-acids, any genes in that set that were < 80 or > 120 amino-acids long would be filtered out. This is done in an effort to mitigate potentially spurious matches that may not be homologs and would add noise to the tree. Second, after this length filter on genes within each SCG target, each individual SCG target is retained only if usable hits remain in at least the fraction of genomes specified by ‘`-r | --gene-rep-cutoff`’ (default 0.10). For example, with 100 input genomes, if a given SCG target had hits detected in only 9 of the genomes, that target SCG as a whole would be removed from the analysis.

Genomes are filtered based on representation of the SCGs that survived the gene-filtering stage. A genome is retained only if it contains usable hits to at least the fraction of remaining target SCGs specified by ‘`-G | --genome-hits-cutoff`’ (default 0.50). For example, if there are 100 target SCGs remaining after the individual SCG-target filtering discussed above, any genome with < 50 hits identified would be dropped from the. In the default single-copy mode, these must be unique, exactly single-copy hits in each genome to contribute to this count. As mentioned, while in best-hit mode, any SCG with at least one accepted hit can contribute (i.e., multicopy hits are not excluded). GToTree records the representation of each SCG through these filtering stages and the stage/reason for any removed genome is reported in the run-summary tables.

#### 2.2.4 Align, trim, format, and concatenate SCGs

Each retained SCG set is aligned independently with MUSCLE (Edgar, 2004). Individual gene alignments are then trimmed with trimAl (Capella-Gutiérrez, Silla-Martínez, & Gabaldón, 2009) using its ‘`--automated1`’ setting. After trimming, any retained genome lacking a given SCG target has its SCG sequence represented by a gap-only sequence of the appropriate alignment length so every SCG alignment contains the same set of genomes. The SCG alignments are then concatenated, separated by short spacer sequences (five X characters for amino-acid mode or six N characters for nucleotide mode). GToTree also writes text and NEXUS partition files recording the coordinate range contributed by each SCG in the concatenated alignment facilitating downstream phylogenetic analysis using partitioned models.

#### 2.2.5 Optionally relabel the headers in the alignment with taxonomy or custom IDs

It can be convenient to add taxonomy and/or custom labels to the headers in the alignment, as they then become the labels in the final tree facilitating exploration and annotation. This can be done either by providing a mapping file with what to append to, or set as, the final label. Or the user can add the ‘`--add-gtdb-tax`’ or ‘`--add-ncbi-tax`’ flags, and specify which of the taxonomic ranks they would like added with the ‘`--lineage-ranks`’ parameter. This will produce an alignment file with modified names that then end up in the final tree, making it easy to search and label the tree. All input and modified labels are captured in an output summary table.

#### 2.2.6 Infer the phylogenomic tree

Unless tree construction is disabled with `-N`, the concatenated alignment is passed to the selected treeing program. VeryFastTree (Piñeiro & Abuín, 2020) is the default, with FastTree (Price, Dehal, & Arkin, 2009), FastTreeMP (Price, Dehal, & Arkin, 2010), and IQ-TREE (Nguyen, Schmidt, Haeseler, et al., 2014) also supported. Nucleotide-mode FastTree or VeryFastTree runs use nucleotide GTR settings, defaults with amino-acids, and IQ-TREE uses ModelFinder (Kalyaanamoorthy, Minh, Wong, et al., 2017) and 1,000 ultrafast bootstrap replicates for either nucleotides or amino-acids. The inferred tree is then midpoint-rooted and written with the final genome labels, which may include user-provided mappings and/or GTDB or NCBI taxonomic lineage information. A non-mid-point rooted tree is also preserved in the outputs. The produced concatenated alignment is always included in the outputs (along with a partitions file, as noted above), enabling the user to perform more finely tuned phylogenetic estimation with any desired tree program and parameters.

### 2.3 Primary outputs

The primary outputs from GToTree include: the final concatenated SCG alignment and a midpoint-rooted (and the initial unrooted) phylogenomic tree; a per-genome summary table describing input source, SCG recovery, taxonomy when requested, whether each genome was retained, and final label if it was altered; an SCG hit-count table; per-SCG filtering summaries; partition files for the concatenated alignment; run logs; and a run-specific “citations.txt” file. When KO (Kanehisa, Sato, Kawashima, et al., 2016) or Pfam (Mistry, Chuguranksy, Williams, et al., 2021) searches are requested, GToTree additionally reports annotation counts and hit sequences and generates Interactive Tree of Life (iToL)-compatible (Letunic & Bork, 2024) files for visualizing those annotations on the resulting tree. Notes explaining total input genomes, target SCGs, how many of each made it through the entire workflow, and how many positions were in the final alignment are all printed to the terminal and stored in a log file for each run.

#### 2.3.1 Facilitating citing tools used

GToTree depends on several tools throughout its workflow, and those used can vary from one run to the next given inputs and settings. For instance, some runs don’t need to use prodigal (Hyatt, Chen, LoCascio, et al., 2010) for gene-calling if all input genomes had amino-acid sequences already available. For the purposes of publications, it is important that users appropriately cite all programs that were used in order to give the developers of those programs the credit they deserve. To make it easier for the user to be able to track which programs and versions were used, every GToTree run dynamically produces a “citations.txt” file that holds this information specific to that run.

## 3. Main feature additions since the initial GToTree release

Numerous improvements have been made in terms of robustness (such as in processes like downloading reference genomes) and in terms of quality-of-life (in areas such as printouts and feedback being much cleaner and informative with progress bars for all main stages). But this section specifically highlights some new features that affect how users can utilize GToTree. Some of these have been added since the initial publication, but most are newly available as of GToTree v2.

### 3.1 Taxa names for input-reference selection and dereplication

GToTree v1 required the user to gather their own reference assembly accessions, which was still more convenient than needing to wrangle all the genomes themselves, but left room for improvement. Now the user can simply specify the taxa they would like included in the tree with the ‘`-w | --wanted-ref-tax`’ parameter. By default, GTDB is the source taxonomy searched, but the user can specify ‘`--source ncbi`’ if wanting to use NCBI. GToTree identifies the rank and domain of the requested taxon, but exposes optional ‘`--target-rank`’ and ‘`--target-domain`’ parameters if needed to disambiguate the input taxon. Candidate genome assemblies are then gathered under the resolved taxa. GTDB selections use GTDB representative genomes as the starting pool by default, which can be adjusted with the ‘`--gtdb-section`’ parameter, while NCBI selections can be directed to RefSeq or GenBank sections with the ‘`--ncbi-section`’ parameter. If there are known unwanted genomes under a given taxon, their asssembly accessions can be passed through ‘`--exclusion-list`’ to be explicitly excluded.

Automatic dereplication is available to users through the ‘`--derep-rank`’ in order to keep trees reasonably sized while retaining the desired breadth of diversity. By default, GToTree has the ‘`--derep-rank`’ parameter set to “auto”, which will generally be 2 ranks finer than the target rank. Meaning, if the target rank is at the domain level (e.g., “Bacteria”), GToTree will dereplicate to 1 genome per class (domain -> phylum -> class). Or if the target rank is at the phylum level (e.g., Pseudomonadota), the default “auto” dereplication will yield 1 genome per order (phylum -> class -> order). This works the same for all ranks down to genus and species, where for both, GToTree will dereplicate to 1 genome per species with derep-rank set to auto. For eukaryotic targets (available through ‘`--source ncbi`’), the automatic settings use one rank finer than the target rather than two in order to limit the number of genomes that might be pulled (in consideration of genome sizes). An explicit ‘`--derep-rank`’ can always be provided to override the default auto heuristics, and setting it to ‘off’ will disable any dereplication.

### 3.2 Expanded SCG-sets

A main GToTree run can work with any SCG sets prepared as HMM profiles with incorporated gathering thresholds per target-gene passed to the ‘`-H`’ parameter, but there are also 46 prepackaged SCG HMM sets spanning various taxonomic groups available to users. Forty-five of these are newly created with GToTree v2, based on GTDB (Parks, Chaumeil, Mussig, et al., 2025) release 232. The remaining set is a previously established universal set of 16 genes useful for spanning all 3 domains (Hug, Baker, Anatharaman, et al., 2016). All of the new SCG sets were generated with the included helper ‘`gtt gen-scg-hmms`’, detailed in the forthcoming section on sub-commands.

A SCG-set was made for every phylum (in GTDB release 232) that had either at least 100 unique genera or at least 1,000 genomes within it. Additionally, phyla of known general interest not meeting either of those criteria, and some classes of general interest were included. The full code and process for selecting which taxa to generate prepackaged SCG HMMs for is included in the GitHub repository. All available prepackaged SCG-sets can be viewed with ‘`gtt hmms`’.

### 3.3 Sub-commands/helpers

#### 3.3.1 Generating new SCG HMMs

SCG HMMs used within GToTree v2 are generated with the same process that was used for the initial GToTree (Lee, 2019), but the process is now automated within a helper program available to all users: ‘`gtt gen-scg-hmms`’. Similar to a main GToTree run, this can accept any combination of the same five sources for input genomes, including taxa names, and will generate a new SCG-set suitable for the input genomes based on the following procedure:

1. Download all current Pfam HMMs
2. Filter to only Pfams covering >= 50% of their underlying proteins
3. Scan all input genomes for the filtered Pfams (using HMMER with gathering threshold cutoffs)
4. Select only Pfams with exactly 1 copy detected in >= 90% of the source genomes (this parameter is tunable; 90 is the default and what was used for the prepackaged SCG HMMs)
5. If ‘`--max-hmms`’ is set, retain only a specified number of SCG targets (as more is not always necessary or better)

#### 3.3.2 KO/Pfam searching

GToTree also facilitates KEGG Orthology (KO), via KOFamScan (Aramaki, Blanc-Mathieu, Endo, & al., 2019), and/or protein family (Pfam) searching. This can be done through a regular GToTree run by passing the target IDs to either ‘`-K`’ for KOs or ‘`-p`’ for Pfams, in which case all input genomes will be searched at the same time the SCGs are being searched, or by using the standalone helper program ‘`gtt search-annotations`’ for a faster approach when a tree is not of interest. The helper program provides the same benefit as the main GToTree program by taking any input combination of wanted reference taxa, NCBI accessions, or local genomes in several formats. In both cases, the outputs will include the annotated sequences and a counts-per-searched-annotation summary table, and if done in a full GToTree run, iToL-compatible files for each searched KO/Pfam ID will also be produced. These files can then be dropped onto the tree in the iToL web-interface for quickly highlighting the searched functions across the generated tree (see example in section 4.2 below).

### 3.4 Resume capabilities

GToTree v2 can resume interrupted runs with `’-R | --resume’`. The program stores per-genome processing/search status and completion state for the major pipeline stages, allowing completed work to be reused rather than starting again from the beginning. Before resuming, GToTree compares a fingerprint of the inputs and settings that can affect the results against those of a previous run. If they differ, resuming is refused, preventing outputs from incompatible runs from being mixed. Intermediate and final files that can be reused are written or finalized atomically where appropriate, reducing the chance that an interrupted write is mistaken for a completed result on restart.

### 3.5 Partitions files

GToTree v2 automatically writes partition files describing the boundaries of each SCG within the final concatenated alignment. A text file and a NEXUS-formatted “partitions.nex” file are produced, making the gene-wise alignment coordinates directly available for downstream phylogenetic analyses or alternative tree-building workflows that use partition information.

### 3.6 Nucleotide mode

If building a tree with very closely related genomes, users may prefer the greater resolution that can come from using nucleotide sequences instead of amino-acid sequences for treeing. GToTree can be run in nucleotide mode (by passing the `’-z’` flag) to accomplish this task. Amino-acid sequences are still searched with HMMER for the target SCGs being used, but their nucleotide counter parts will be passed along to the aligning and ultimately the treeing steps.

## 4. Example use-cases

### 4.1 Creating a phylogenomic tree with references and your own local genomes

One common use-case of GToTree would be after one or more genomes have been assembled and/or recovered as MAGs and then taxonomically classified (e.g., with GTDB-Tk (Chaumeil, Mussig, Hugenholtz, et al., 2020)). At this point, a standard next step would be to place them into a phylogenomic tree with references to see where the newly recovered genomes sit in an evolutionary context. To do this with GToTree, the user can provide those newly recovered genome fastas, specify the relevant reference taxon spanning the desired breadth of diversity, and generate a de novo phylogenomic tree in one command-line call. Taxa selection of references, dereplication of references within the specified taxa, SCG-set choice, and optional taxonomic/lineage relabeling are all performed within the run automatically unless the user instructs otherwise. All of the examples below used GTDB release 232 as the source of reference genomes.

#### 4.1.1 Making an *Alteromonas* tree with a newly recovered genome

In this example, the user has a new *Alteromonas* isolate genome or MAG and they want to place it into an evolutionary context with other *Alteromonas* genomes. This can be done with following command, where ‘`-w Alteromonas`’ specifies the reference genomes to include and ‘`-f my-new-genome.fasta`’ is for the input, local genome fasta:

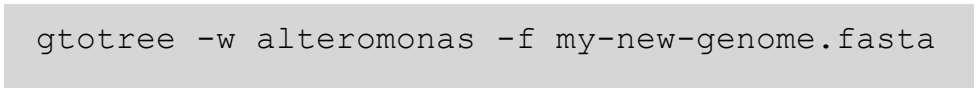

As mentioned above, by default, GToTree will have the ‘`--derep-rank`’ parameter set to “auto”, which is typically two ranks finer than the target rank (see details in Section 3.1). In this *Alteromonas* example, with a target rank of genus, it can only go one rank finer and would dereplicate at the species level leaving one reference genome per unique species. If wanting to perform no dereplication at all, ‘`--derep-rank off`’ could be passed. In this instance, this command gathered 79 genomes, one for every unique *Alteromonas* species in GTDB release 232. Having specified a wanted reference taxon, the command above also auto-selects the prepackaged Gammaproteobacteria SCG set to use which holds 108 target genes. On a standard laptop, using 16 jobs, this takes about 2.5 minutes. If specifying the prepackaged Universal SCG set (Hug, Baker, Anatharaman, et al., 2016), it takes about 30 seconds.

It is also typically useful to include ‘`--add-gtdb-tax`’ (or ‘`--add-ncbi-tax`’ to use NCBI), which would add taxonomic information to the labels. In this particular case, also including ‘`--lineage-ranks genus,species`’ tells GToTree to only include those ranks in the labels which would be helpful as all genomes are of the same genus, and higher rank information would be redundant.

#### 4.1.2 Adding newly recovered MAGs into a tree spanning known bacterial diversity

In this example, the user just recovered several bacterial MAGs from a metagenomics study, and they want to create a high-level phylogenomic tree of their distribution across the bacterial domain (Fig. 2). This could be done with the following:

**Fig 2.**
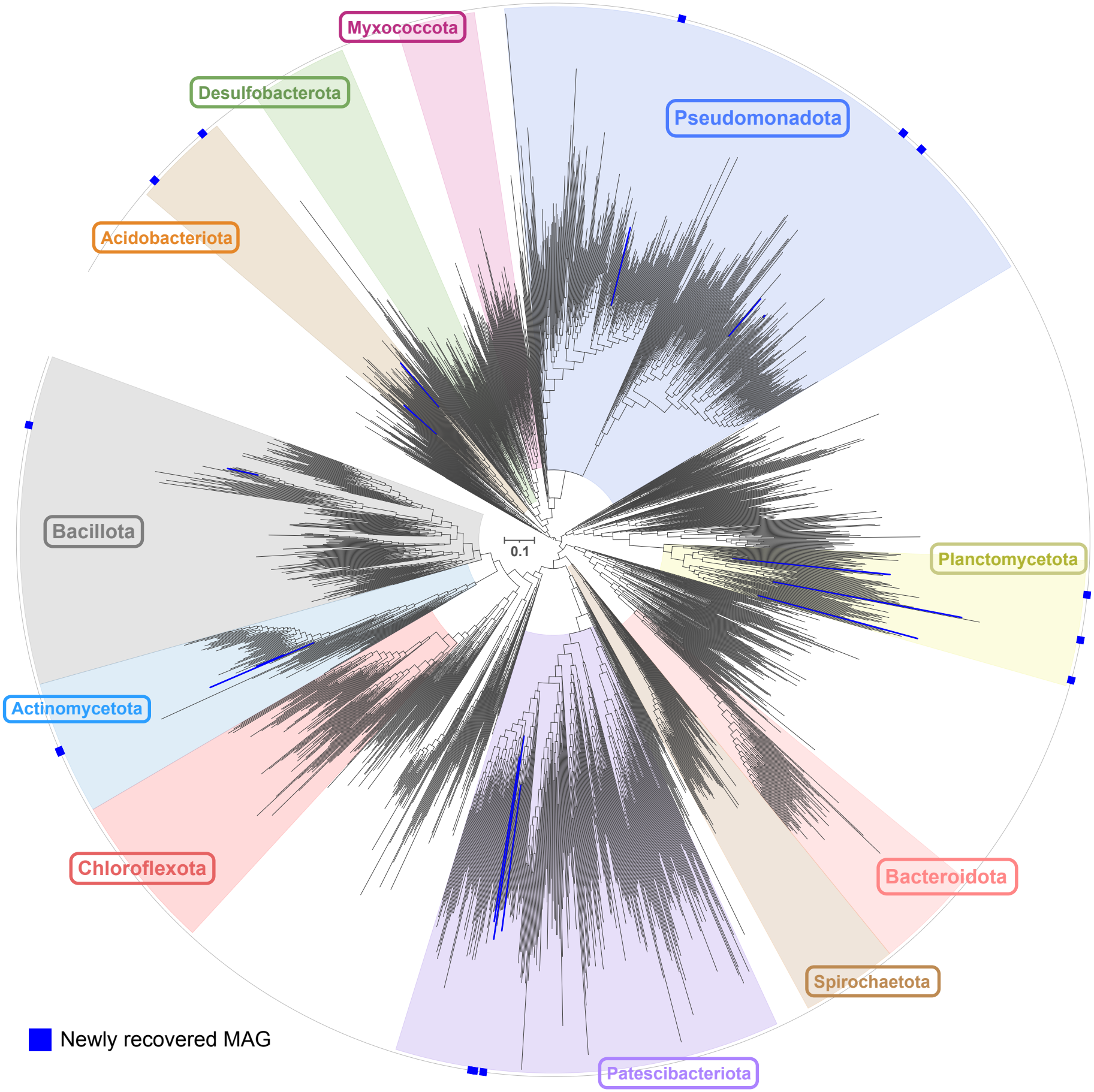
A bacterial phylogenomic tree dereplicated at the order rank built with newly recovered MAGs demarcated by blue squares and branches. The tree includes 2,152 genomes, one representative per order, after 35 genomes were dropped from analysis due to having too few single-copy gene hits. It is based on 52 genes from the bacterial SCG-set prepackaged with GToTree. The iToL-compatible files produced by the run enabled easily adding the blue boxes and branches for those belonging to newly recovered MAGs. Labels were added with a vector-graphics editor (Affinity Designer).

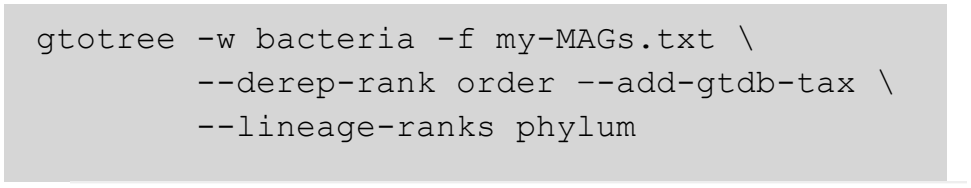

Where ‘`-w bacteria`’ denotes we want to select bacterial reference genomes and ‘`-f my-MAGs.txt`’ specifies a file holding the paths to the input local genome fasta files. The auto-dereplication here would have acted on the input rank of domain and therefore dereplicated to the rank class. However, ‘`--derep-rank order`’ was explicitly set to override the auto-dereplication to better fill out the tree with more representatives, here yielding 2,187 genomes. To make exploring and beautifying the tree easier, ‘`--add-gtdb-tax`’ and ‘`--lineage-ranks phylum`’ were also added so all entries had their phylum in their label name on the final tree.

Utilizing the iToL-compatible files produced with the GToTree run enables easy highlighting of the input MAGs on the iToL website by simply dragging and dropping them onto the tree. And some modifications in a vector-graphics editor resulted in the final depicted tree (Fig. 2).

### 4.2 Exploring functional traits across taxa

This section highlights searching for specific functional annotations while making a phylogenomic tree. This example demonstrates how to examine the distribution of the *nifHDK* genes, key genes involved in nitrogen fixation, across cyanobacteria. Local genomes are not required, and in this instance the user only provides the taxa of interest, which is those under the phylum Cyanobacteriota, and the KO terms they want to scan for (Fig. 3).

**Fig 3.**
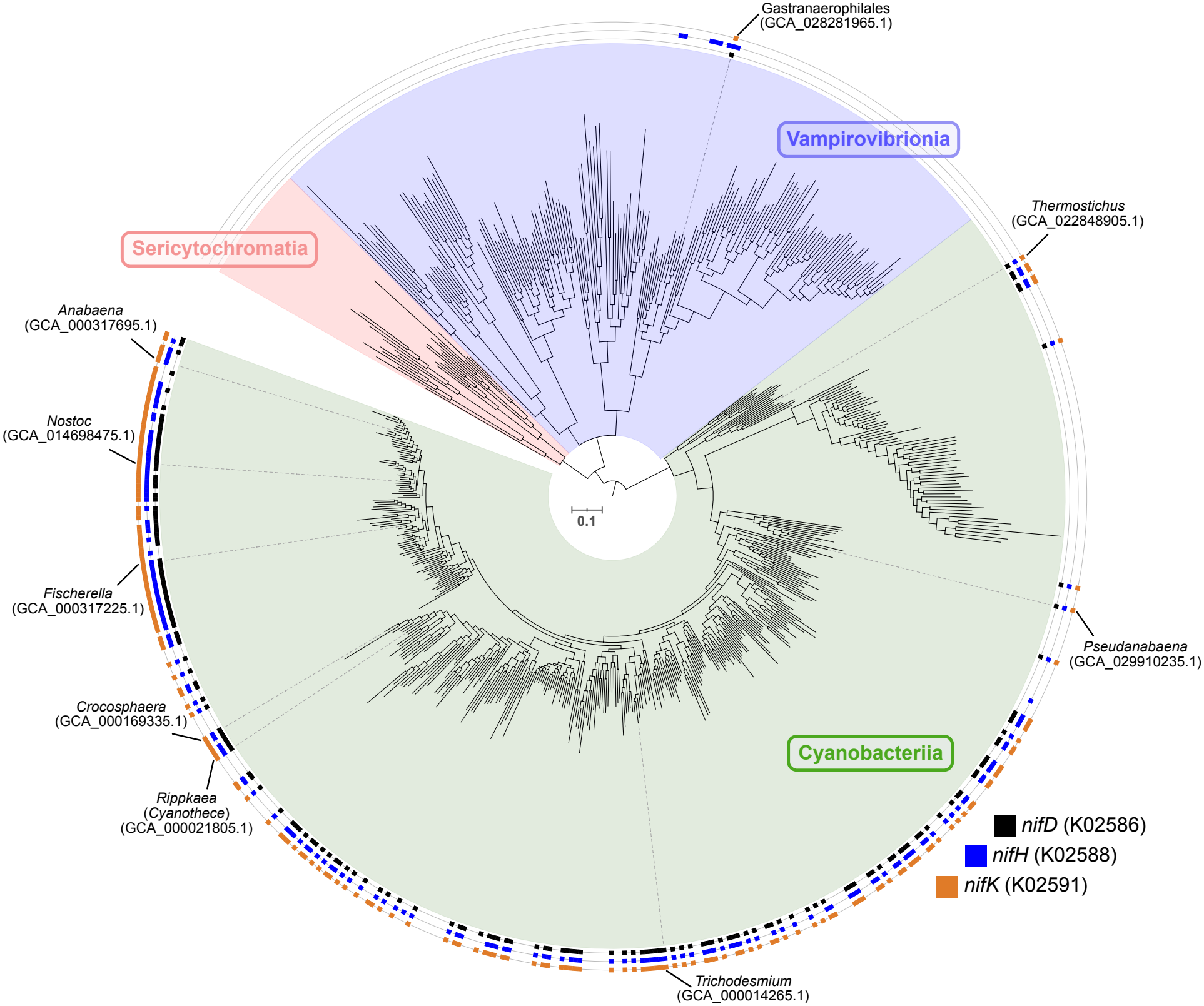
A cyanobacterial phylogenomic tree dereplicated at the genus rank showing the detection of 3 key genes involved in nitrogen fixation. The tree includes 646 genomes, representing one per genus, and is based on a 119-SCG-set suitable for cyanobacteria that is prepackaged with GToTree. Classes and some commonly studied nitrogen-fixing genera are labeled. The iToL-compatible files for the gene-detection symbols around the outer circles are automatically produced by GToTree. The clade coloring was done within iToL, and labels were added with a vector-graphics editor (Affinity Designer).

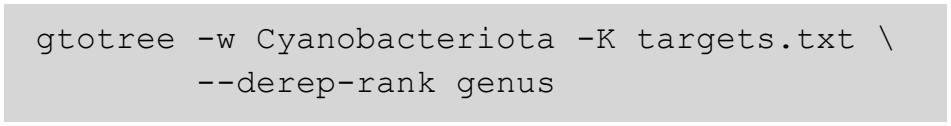

Here it is specified to dereplicate at the genus level so that there will be one genome per genus in the tree in order to have a better representation of the phylum’s diversity, as the default of 2-ranks finer would have only yielded one genome per order (phylum target -> class -> order). The above command: gathers all genomes in the Cyanobacteriota phylum within GTDB (the default reference source); dereplicates them at the genus rank leaving one per genus (which was 646 genomes with GTDB release 232); auto-selects the appropriate target-SCG HMMs to use from the prepackaged one (which in this case is a cyanobacterial set holding 119 targets); and, while processing the individual genomes, also searches for the specified KO terms provided in the “targets.txt” file. The run produces the necessary iToL-compatible files for all searched KOs (or Pfams if provided), and those files can be dropped onto the tree in the iToL website. As mentioned, the tree presented in Fig. 3 contains one representative per genus, serving as a broad-level view that is still manageable as a static figure. Constructing this same type of tree specifying a genus-level target, or setting ‘`--derep-rank off`’, would provide a view of all available genomes within the target taxon.

## 5. Conclusion

GToTree v2 represents a complete rewrite of the original GToTree, resulting in a more robust and maintainable codebase. But moreover, on the user side, it adds improved feedback and progress reporting, included-reference specification via taxonomy, optional rank-based dereplication, automatic SCG-set selection of 46 prepackaged sets, resume capabilities, and more. GToTree has been widely adopted for microbial phylogenomics since its initial publication (Lee, 2019), and with these improvements in v2 it will continue to give more researchers the capability to create phylogenomic trees to aid in their research.

## Use of AI in code development

Anthropic’s Claude was used through its web interface (claude.ai) for help with individual modules, functions, and writing unit tests while converting GToTree v1 to v2. All AI-assisted code was manually inspected and tested before incorporation into the codebase.

## Acknowledgements

Part of the computational component of this work was performed on cloud-computing resources made available by the NSF-supported ACCESS (Boerner, Deems, Furlani, et al., 2023) via JetStream2 (Hancock, Fischer, Low, et al., 2021) through allocation BIO260346.

## References

Aramaki, T., Blanc-Mathieu, R., Endo, H., et al. (2019). KofamKOALA: KEGG Ortholog assignment based on profile HMM and adaptive score threshold. Bioinformatics, 10.1093/bioinformatics/btz859.

Boerner, T. J., Deems, S., Furlani, T. R., et al. (2023). ACCESS: Advancing Innovation: NSF’s Advanced Cyberinfrastructure Coordination Ecosystem: Services and Support. Practice and Experience in Advanced Research Computing 2023, 10.1145/3569951.3597559.

Capella-Gutiérrez, S., Silla-Martínez, J. M., and Gabaldón, T. (2009). trimal: a tool for automated alignment trimming in large-scale phylogenetic analyses. Bioinformatics, 10.1093/bioinformatics/btp348.

Chaumeil, P., Mussig, A. J., Hugenholtz, P., et al. (2020). GTDB-Tk: a toolkit to classify genomes with the Genome Taxonomy Database. Bioinformatics, 10.1093/bioinformatics/btz848.

Eddy, S. (2011). Accelerated Profile HMM Searches. PLoS Computational Biology, 10.1371/journal.pcbi.1002195.

Edgar, R. (2004). MUSCLE: multiple sequence alignment with high accuracy and high throughput. Nucleic Acids Research, 10.1093/nar/gkh340.

Hancock, D. Y., Fischer, J., Lowe, J. M., et al. (2021). Jetstream2: Accelerating cloud computing via Jetstream. Practice and Experience in Advanced Research Computing 2021, 10.1145/3437359.3465565.

Hug, L. A., Baker, B. J., Anatharaman, K., et al. (2016). A new view of the tree of life. Nature Microbiology, 10.1038/nmicrobiol.2016.48.

Hyatt, D., Chen, G., LoCascio, P. F., et al. (2010). Prodigal: prokaryotic gene recognition and translation initiation site identification. BMC Bioinformatics, 10.1186/1471-2105-11-119.

Kalyaanamoorthy, S., Minh, B. Q., Wong, T. K., et al. (2017). ModelFinder: fast model selection for accurate phylogenetic estimates. Nature Methods, 10.1038/nmeth.4285.

Kanehisa, M., Sato, Y., Kawashima, M., et al. (2016). KEGG as a reference resource for gene and protein annotation. Nucleic Acids Research, 10.1093/nar/gkv1070.

Kitts, P. A., Church, D., Thibaud-Nissen, F., et al. (2015). Assembly: a resource for assembled genomes at NCBI. Nucleic Acids Research, 10.1093/nar/gkv1226.

Larralde, M., & Zeller, G. (2023). PyHMMER: a Python library binding to HMMER for efficient sequence analysis. Bioinformatics, 10.1093/bioinformatics/btad214.

Lee, M. (2019). GToTree: a user-friendly workflow for phylogenomics. Bioinformatics, 10.1093/bioinformatics/btz188.

Letunic, I., & Bork, P. (2024). Interactive Tree of Life (iTOL) v6: recent updates to the phylogenetic tree display and annotation tool. Nucleic Acids Research, 10.1093/nar/gkae268.

Mistry, J., Chuguranksy, S., Williams, L., et al. (2021). Pfam: The protein families database in 2021. Nucleic Acids Research, 10.1093/nar/gkaa913.

Nguyen, L., Schmidt, H. A., Haeseler, A., et al. (2014). IQ-TREE: A Fast and Ekective Stochastic Algorithm for Estimating Maximum-Likelihood Phylogenies. Molecular Biology and Evolution, 10.1093/molbev/msu300.

Parks, D., Chaumeil, P., Mussig, A. J., et al. (2025). GTDB release 10: a complete and systematic taxonomy for 715,230 bacterial and 17,245 archaeal genomes. Nucleic Acids Research, 10.1093/nar/gkaf1040.

Piñeiro, C., & Abuín, J. M. (2020). Very Fast Tree: speeding up the estimation of phylogenies for large alignments through parallelization and vectorization strategies. Bioinformatics, 10.1093/bioinformatics/btaa582.

Price, M. N., Dehal, P. S., & Arkin, A. P. (2009). FastTree: Computing Large Minimum Evolution Trees with Profiles instead of a Distance Matrix. Molecular Biology and Evolution, 10.1093/molbev/msp077.

Price, M. N., Dehal, P. S., & Arkin, A. P. (2010). FastTree 2 – Approximately Maximum-Likelihood Trees for Large Alignments. PLOS One, 10.1371/journal.pone.0009490.

Schoch, C. L., Ciufo, S., Domrachev, M., et al. (2020). NCBI Taxonomy: a comprehensive update on curation, resources and tools. Database, 10.1093/database/baaa062.

